# Does alpha frequency support temporal parsing in visual perception?

**DOI:** 10.64898/2026.12.13.773660

**Authors:** Kirsten Devolder, Tom Verguts, Raquel E. London

## Abstract

Alpha oscillations have been proposed to define temporal integration windows, such that faster alpha yields finer temporal resolution (the temporal integration window account). Using identical stimuli in a segregation (odd-element) and an integration (missing-element) task, a previous MEG study reported that alpha frequency is strategically adjusted to temporal task demands, being higher when two successive displays must be segregated than when they must be integrated. Given the potentially broad theoretical implications of such a finding, we conducted a higher-powered EEG replication. Alpha frequency was estimated with instantaneous frequency analysis, using both fixed and personalized filters, and with fast Fourier transform estimates. Alpha frequency did not differ between tasks, and Bayesian analyses provided weak to moderate evidence for the null hypothesis. Between participants, higher peak alpha frequency was associated with better segregation, but not with poorer integration, as would be expected under the temporal integration window account; instead, a post-hoc analysis showed that higher peak alpha frequency predicted better overall performance in either task. These findings challenge the hypothesis that alpha frequency determines temporal windows in perception and suggest that alpha frequency reflects the general precision of visual processing, through mechanisms yet to be determined.

## INTRODUCTION

Visual perception unfolds in a dynamic environment in which sensory input continuously changes over time. Yet, the world is typically perceived as stable and coherent rather than as a series of fragmented impressions. Achieving perceptual stability requires the visual system to integrate information across time, enabling the formation of stable percepts^1^, which is called temporal integration. At the same time, the visual system must remain sensitive to rapid changes in the environment^2–4^, thus to individuate events that occur at different moments and do not belong together^5^. This is called temporal segregation.

The idea that temporal integration and segregation depend on temporal integration windows has a long history^6–10^. Events occurring within the same temporal window will be integrated, whereas events occurring in different temporal windows are perceived as distinct. Experimentally, two stimuli presented within approximately 100-125 ms are often perceived as a single event rather than as separate events, suggesting a temporal integration window of roughly 100 ms^1,11^. This time window closely corresponds to the duration of a single alpha cycle (∼10 Hz; ∼100 ms). Alpha-band activity has therefore been proposed to support temporal integration and segregation^1,12,13^. In this theory, sensory information is periodically sampled at alpha frequency. If two events fall in the same alpha cycle, they will be integrated; if two events fall into different cycles of the alpha rhythm, they will be perceived as separate^11,14^.

If each alpha cycle constitutes a temporal integration window, the frequency of the alpha rhythm should determine the temporal resolution of perception: faster alpha oscillations produce shorter cycles and thus shorter integration windows. Between-participant studies have examined whether individual differences in peak alpha frequency (PAF) are associated with differences in temporal integration windows. A meta-analysis of 27 experiments confirmed this relationship, estimating a medium-to-large correlation (r = .46, 95% CI [.39, .53])^15^, although this has not always been replicated^16,17^.

Beyond individual differences, the relationship between alpha frequency and temporal integration windows has also been observed within individuals. Using a two-flash fusion task, Samaha and Postle^14^ found that spontaneous trial-by-trial fluctuations in prestimulus alpha frequency predicted whether two flashes were perceived as one or two, with faster alpha associated with finer temporal resolution. Similarly, trial-by-trial alpha frequency predicted whether a bistable Ternus display was perceived as integrated or segregated^18^. In addition, causal evidence has been obtained through experimental manipulations of alpha frequency. Using transcranial alternating current stimulation (tACS), Cecere et al.^11^ and D’Angelo et al.^19^ showed that experimentally altering alpha frequency was accompanied by corresponding changes in temporal integration; a similar result using rhythmic sensory entrainment was reported by Ronconi et al.^20^. Together, these findings suggest that alpha frequency is closely linked to the temporal resolution of perception, both between and within individuals.

An important question is whether alpha frequency can also be adjusted in a top-down, goal-directed manner according to the temporal requirements of a task. To answer this question, Wutz, Melcher and Samaha^21^ recorded MEG while participants performed both an integration and a segregation task on the same stimuli (Fig. 1). On each trial, participants viewed two rapidly presented, successive grids of annuli separated by a brief temporal interval. Across both grids, one location remained empty, while one annulus was split across the two displays, with each half appearing in a different display. In the segregation task (odd-element task - OET), participants identified the location of the split annulus, which required the two grids to be segregated. In the integration task (missing-element task - MET), participants identified the location of the missing annulus, which required information from both grids to be integrated. The strength of this approach is that temporal segregation and integration are measured in separate tasks, but with identical stimuli, so that any difference between tasks reflects task demands rather than stimulus properties^22^. Moreover, because segregation and integration are each measured in their own right, performance in both tasks can be related to alpha frequency separately. This allows a direct test of a core prediction of the alpha account of temporal integration windows: a shorter window should improve segregation at the cost of integration.

**Figure 1.**
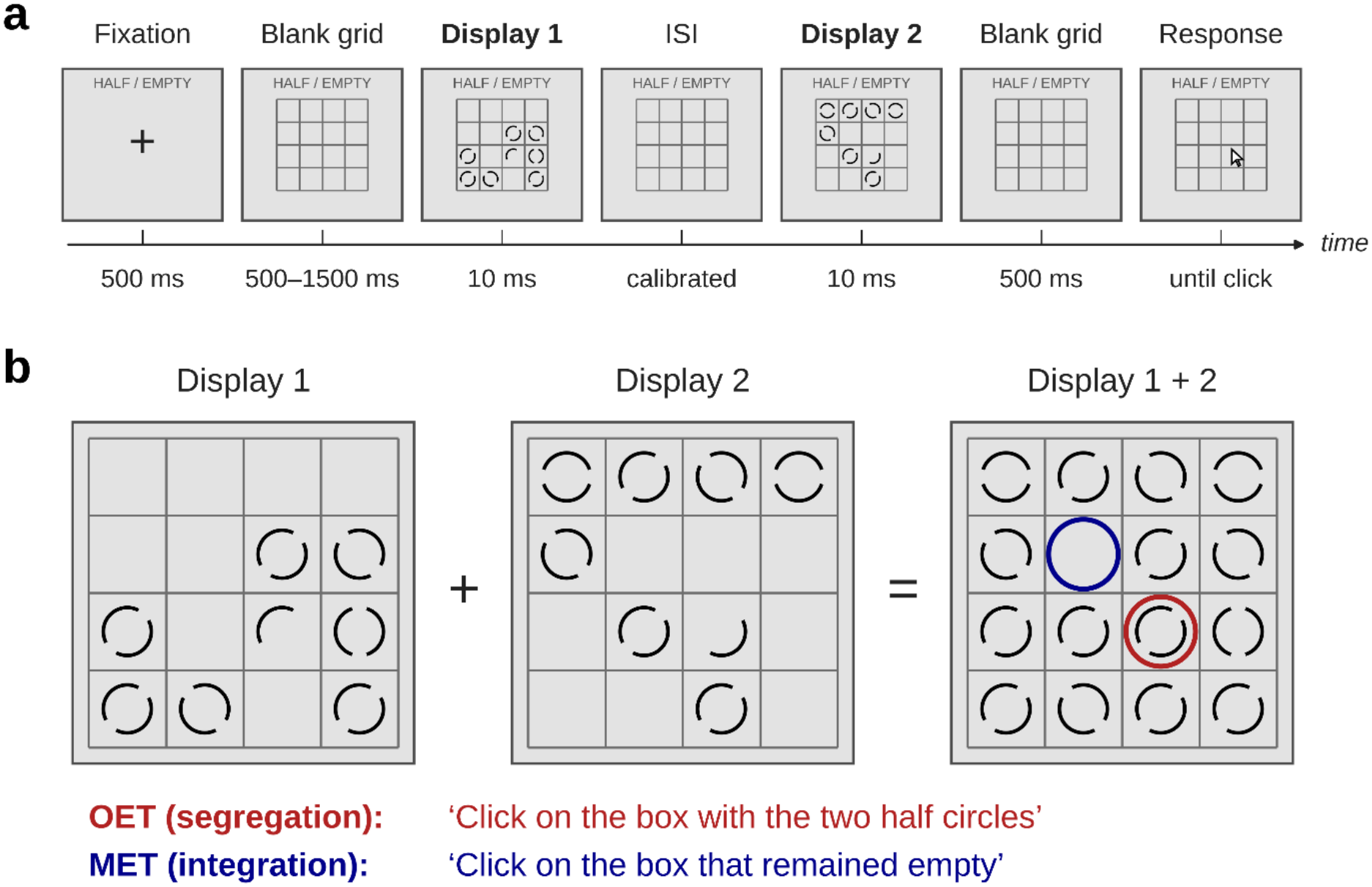
Trial structure of the MET and OET. **a** Trial sequence. Each trial started with a fixation cross (500 ms), followed by a jittered timing period during which an empty grid was displayed (500-1500 ms). Two stimulus displays, each containing seven full annuli and one half-annulus within a 4 × 4 grid, were presented for 10 ms each, separated by a calibrated ISI. After a 500 ms delay, participants indicated their response via mouse click. The stimuli were identical across both tasks. Throughout each trial, the task-specific cue (“HALF” for the OET or “EMPTY” for the MET) remained visible at the top of the screen to remind participants of the instructions for the current block. **b** Example of the two stimulus displays and their combination. In the OET (red), participants identified the position containing two complementary half-annuli, each presented in a different display, a task facilitated by perceptual segregation of the two grids. In the MET (blue), participants identified the grid position that was empty across both displays combined, a task facilitated by perceptual integration of the two grids.

Wutz et al.^21^ found that peri-stimulus alpha frequency systematically differed between the segregation and integration tasks, with higher frequencies observed during the segregation (OET) and lower frequencies during the integration (MET) task. This is consistent with the idea that faster alpha supports finer temporal resolution (i.e., shorter temporal integration windows) whereas slower alpha supports longer integration windows^11,14^. Individual differences in alpha frequency were also marginally related to behavioral performance on the segregation task: participants with higher alpha frequency tended to segregate stimuli at shorter intervals, adding to the evidence for the idea that the alpha cycle determines the length of the temporal integration window. The task-dependent modulation of alpha frequency was later replicated with the same paradigm, also using MEG, by Sharp et al.^23^, who additionally showed that spatial attention accentuates this effect. Similar task-dependent modulation of alpha frequency has been reported with a bistable Ternus display, in which two successive frames are perceived either as element motion (temporal integration) or as group motion (temporal segregation) depending on the interframe interval. When participants judged physically identical stimuli under instructions emphasizing segregation rather than integration, prestimulus alpha frequency was higher^24^.

The possibility that oscillatory frequency, in general, can be strategically modulated is supported by literature on theta oscillations. Specifically, peak theta frequency adapts to task demands, with more demanding working memory tasks being associated with slowing of theta oscillations, consistent with the need for longer processing windows^25,26^. Moreover, theta frequency has been shown to vary adaptively with task difficulty to optimize performance^25,27^ (but see Xu et al.^28^).

Evidence for strategic modulation of alpha frequency currently rests on only a small number of studies and even the basic link between alpha frequency and temporal integration windows is still debated^16,17,29^. The claim that alpha frequency is strategically modulated according to the temporal requirements of the task, therefore, warrants independent, well-powered confirmation.

Here, we aim to replicate the study by Wutz et al.^21^, and attempt to improve on its methodology in several ways. First, both Wutz et al.^21^ (N = 19) and Sharp et al.^23^ (N = 29) relied on relatively modest sample sizes. Moreover, whereas Wutz et al.^21^ collected 250 trials per condition, the replication of Sharp et al.^23^ was restricted to the neutral-cue trials because the primary aim of that study concerned spatial attention. Consequently, only about 75 trials per condition were used in their replication. Although both studies reported significant effects, small samples yield low statistical power, which reduces the likelihood that a statistically significant result reflects a true effect and tends to inflate the estimated effect size^30^. The present study therefore aimed to provide a higher-powered replication by increasing both the sample size (N = 44) and the number of trials per condition (450). Second, their findings rely on instantaneous frequency analysis, a temporally resolved estimation of oscillatory frequency that provides high temporal precision but is sensitive to noise^31,32^. Moreover, the standard 8–12 Hz filter used by Wutz et al.^21^ likely introduced additional noise into the frequency estimation by selectively dampening alpha power for participants whose PAF was nearer the edges of the band-pass filter. Therefore, we used a personalized band-pass filter centered on each participant’s PAF, to improve the accuracy of the instantaneous frequency estimation^33^.

With these methodological improvements, we tested two predictions derived from the temporal integration window account. First, at the within-participant level, we used EEG to test whether alpha frequency was higher during the OET than during the MET, as reported by Wutz et al.^21^, using both instantaneous frequency analysis and fast Fourier transform. Second, at the between-participant level, we tested whether participants with a higher PAF showed better performance on the segregation task and worse performance on the integration task.

## METHODS

### Participants

47 participants were tested (mean age = 25.21, ± 3.49, range = 19-35). Data from 44 participants were included in the study. Three participants were excluded prior to analysis. Their data were affected by persistent head and body movements throughout the experiment, by eye blinks within the critical time window (-1.0 to 0.5 s relative to stimulus onset) on nearly all trials, or by excessive noise across channels caused by a malfunction of the recording equipment, respectively. All participants had normal or corrected-to-normal vision and signed an informed consent form prior to participation. Participants were recruited through the SONA Research Participation System and via social media. They received monetary compensation for their participation. The study was covered by the General Ethical Protocol of the Faculty of Psychology and Educational Sciences of Ghent University.

### Apparatus

Stimuli were presented on a 1920 × 1080 pixel LCD monitor (53 cm width) with a refresh rate of 100 Hz. The accurate timing of the stimuli was confirmed with an oscilloscope. Participants viewed the display from a distance of 94 cm in a dark room, using a chin rest. Spatial stimulus parameters were defined in degrees of visual angle and converted to screen coordinates based on the viewing geometry. The experiment was programmed and presented using PsychoPy. EEG was recorded using a BioSemi ActiveTwo system with 64 electrodes placed according to the international 10-20 system, plus two reference electrodes on the left and right mastoids. Data were recorded at a sampling rate of 1024 Hz.

### Stimuli

A schematic of the stimuli and trial sequence is depicted in Fig. 1. Each stimulus consisted of a 4 × 4 grid of annular elements presented centrally on a uniform grey background. The grid was visible throughout the trial, with each of the 16 locations clearly demarcated. This grid was added (unlike in Wutz et al.^21^) as an orientation aid to reduce incorrect responses due to imprecise clicking. With this single exception, the stimulus display was identical to that of Wutz et al.^21^. The full stimulus grid spanned 3.5° of visual angle. Each grid element consisted of a black annulus (outer diameter 0.5°, line width 0.06°) split into two complementary halves by a narrow gap. The orientation of this gap, and thus the orientation along which the annulus was split, was randomly selected for each annulus from four possible angles (0°, 45°, 90°, or 135°). Annuli were presented across two successive displays on each trial, with an empty grid during the interstimulus interval (ISI). On every display, 7 of the 16 grid locations contained a full annulus, with 15 of the 16 locations occupied across both displays combined. At one grid location, the annulus was split across time: one half appeared in the first display, then disappeared, and the complementary half appeared in the second display. At another location, an annulus was completely absent from both displays. Both a split annulus and an empty location were present on every trial in each task.

### Design

The experiment employed a within-subject design with two task conditions. The physical stimulus sequence was identical across task conditions; only the task instruction differed. In the temporal segregation task (OET; Fig. 1), the instruction was ‘click on the box with two half circles’. Thus, participants were asked to click on the location at which complementary halves of the annulus appeared sequentially across the two displays. This required temporal segregation because the two displays needed to be kept apart to perceive the two half circles. In the temporal integration task (MET; Fig. 1), participants had to click on the grid location that remained empty across both stimulus displays. This required temporal integration because participants had to integrate the two displays in order to perceive which box was empty.

The experiment consisted of a calibration phase and a main experimental phase. The calibration phase was designed to determine a participant-specific ISI at which performance in the OET and MET was matched. Participants first completed four short practice blocks to familiarize themselves with the task instructions. In the first two practice blocks, ISIs were chosen to strongly favor the relevant task (90 ms for the OET, 20 ms for the MET), stimulus displays were presented for 20 ms, and feedback was provided after each trial. The subsequent two practice blocks used an ISI of 50 ms and the standard display duration of 10 ms, and no feedback was provided. After the practice phase, participants completed four calibration blocks (two OET and two MET blocks), each consisting of 49 trials. Within these blocks, the ISI between the two stimulus displays varied across trials from 10 to 70 ms in steps of one display frame (10 ms at a refresh rate of 100 Hz). Each ISI was presented 7 times per block. Based on the behavioral performance as a function of the temporal separation between the two displays, we defined a participant-specific ISI at which task difficulty was equated between the two tasks (see *Behavioral data analysis*). This ISI was held constant throughout the main experimental phase.

The main experiment consisted of 20 blocks of 45 trials each (900 trials in total; 450 per condition). Task conditions alternated across blocks and block order was counterbalanced across participants based on participant number, such that half of the participants began with the OET and half began with the MET.

### Procedure

Each trial followed the same structure in both the calibration and main experimental phases. Trials started with a central fixation cross presented for 500 ms, followed by a blank grid display presented for a randomly jittered interval between 500 and 1500 ms. Two successive stimulus displays were then presented, each shown for 10 ms and separated by an ISI that varied across trials during the calibration phase and was fixed at the participant-specific value during the main experimental phase. After the second stimulus display, the empty grid remained visible for 500 ms, after which a mouse cursor appeared at the center of the screen and participants indicated their response by clicking on a grid location, without a time limit. The clicked location was highlighted briefly before the next trial started (Fig. 1). Participants were instructed to maintain fixation at the center of the screen throughout the trial. To remind participants of the task condition, the words “half” (i.e., OET) or “empty” (i.e., MET) were presented continuously above the stimuli.

During the calibration phase, stimulus contrast was fixed at 62.5%. During the main experimental phase the contrast of the annuli was adjusted adaptively to keep performance close to 50% correct. Following Wutz et al.^21^, contrast was evaluated after each pair of consecutive blocks (one of each condition) and adjusted in steps of 12.5% within a range of 25% to 100%. Because Wutz et al.^21^ did not report a starting contrast or the accuracy thresholds used to trigger an adjustment, these were defined as follows: contrast started at 62.5% and was decreased when mean accuracy across the block pair exceeded 60%, increased when it dropped below 40%, and remained unchanged otherwise.

### Behavioral data analysis

For each participant, accuracy was computed separately for each ISI and task condition, and a four-parameter logistic function was fitted to these data for each task:

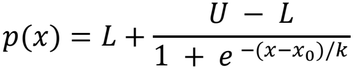

Where *p*(*x*) is the proportion of correct responses at ISI *x* (expressed in display frames; 1 frame = 10 ms), *L* and *U* are the asymptotic accuracies at short and long ISIs, respectively, *x*_0_ is the midpoint of the function, and *k* is a scale parameter determining its steepness. Because *L* and *U* were estimated freely, the function could capture both increasing (OET) and decreasing (MET) accuracy, as well as performance levels that did not reach floor or ceiling. Both asymptotes were constrained to [0,1], *x*_0_ to non-negative values and *k* to values ≥ 0.001. Starting values were *L* = 0.05, *U* = 0.95, *x*_0_ = the median ISI and *k* = one sixth of the range of ISIs tested. Functions were fitted using nonlinear least squares as implemented in SciPy^34^, with a maximum of 20.000 function evaluations. Goodness of fit was quantified using *R*², computed across ISIs for each participant and task.

The fitted functions served two purposes, following Wutz et al.^21^. First, they were used to determine the participant-specific fixed ISI for the main experimental phase, defined as the intersection point of the fitted functions for the OET and the MET, rounded to the nearest display frame (10 ms). This procedure matched performance across task conditions, thereby controlling for task difficulty. Second, the fitted functions were used to derive behavioral indices of task performance. For each task separately, the threshold was defined as the ISI at which the fitted function of that task crossed 50% correct. Better performance corresponds to lower thresholds in the OET and higher thresholds in the MET. Threshold estimates were constrained to a range of 10 to 100 ms, thereby allowing estimates extrapolated beyond the tested ISI range (10-70 ms). Estimates falling outside this range were set to the nearest boundary value; this occurred for 2 participants in the OET and 8 participants in the MET. These thresholds were used in the individual-differences analyses (see below).

To verify that task difficulty was matched during the main experimental phase, mean accuracy was compared between the OET and MET using a two-sided paired-samples *t*-test.

### EEG data analysis

#### Preprocessing

Continuous EEG data were preprocessed using standard procedures in EEGLAB (MATLAB)^35^. Data were initially referenced to the averaged mastoids, after which the remaining external channels were removed. Data were downsampled to 256 Hz (using EEGLAB’s default anti-aliasing filter) and band-pass filtered between 0.5 and 40 Hz using a zero-phase, non-causal windowed-sinc FIR filter (Hamming window; filter order 1690; transition bandwidth 0.5 Hz). Data were then segmented into epochs time-locked to the onset of the first stimulus display, spanning from -2.01 to 1.51 s (without baseline correction), exceeding the analysis window to absorb edge artifacts. Trials with response times exceeding the participant’s condition mean by more than 2 standard deviations were excluded. Artifact rejection was performed through visual inspection. Trials containing eye blinks or excessive noise occurring between -1.0 and 0.5 s relative to stimulus onset were removed. This resulted in a median rejection of 164 trials per participant (range 48-382). Noisy channels were identified through visual inspection, removed and interpolated using spherical spline interpolation (median 2 channels per participant, range 0-8), after which the data were re-referenced to the average. Independent component analysis (ICA) was used to visually identify and remove residual eye blinks from the data (median 1 component per participant, range 0-2).

To dissociate stimulus-evoked and induced activity, event-related potentials (ERPs) were computed separately for each participant and task condition by averaging trials time-locked to stimulus onset. Induced activity was obtained by subtracting this evoked activity from the single-trial data. Specifically, for each condition, the corresponding ERP was subtracted from every individual trial. With the exception of the GED (see below), all analyses were performed on this induced dataset.

#### PAF estimation and spatial filtering

Because the peak frequency of alpha oscillations varies substantially across individuals, applying a fixed band-pass filter (e.g., 8-12 Hz) can lead to inaccurate estimation of instantaneous frequency. When the filter is not centered on an individual’s PAF, oscillatory power may be severely over- or underestimated^33^. To avoid bias in the frequency estimate, instantaneous alpha frequency was therefore extracted using the method described by Cohen^31^ and Samaha and Cohen^36^, with the modification of using personalized band-pass filters centered on each participant’s PAF.

PAFs were estimated using generalized eigendecomposition (GED)^37^, a dimension reduction and source separation method that constructs a spatial filter to enhance a specified contrast. This approach avoids the need for manual channel selection and accommodates individual differences in alpha topography. In this case we specified the filter to maximize power in the alpha band relative to power in the broadband signal (i.e., the preprocessed data without additional filtering, containing frequencies between 0.5 and 40 Hz). Applying the spatial filter to the multichannel data yields a component whose variance is dominated by the frequency band of interest, with broadband and unrelated activity suppressed. This constructs a personalized spatial filter and increases the probability of isolating alpha activity for each participant. GED was applied to the cleaned sensor-level data prior to ERP subtraction, from a time window spanning -0.5 to 0.5 s relative to stimulus onset, pooled across both task conditions, such that the spatial filter did not depend on the comparison between tasks. Narrowband activity was obtained by applying a Gaussian band-pass filter centered at 10 Hz with a full width at half maximum of 6 Hz, thus covering approximately 7-13 Hz. Note that this filter was used only to construct the covariance matrix from which the spatial filter was derived; PAF itself was estimated in a separate subsequent step (see below). Trial-wise covariance matrices were averaged after excluding trials whose Euclidean distance to the mean covariance matrix was more than 3 SD above the mean distance. Components were ranked according to their eigenvalues, reflecting the relative strength of narrowband rhythmic activity, and the component with the largest eigenvalue was taken to represent the dominant alpha-generating source. Its topography was visually inspected for each participant to confirm a plausible alpha distribution. Its time series was reconstructed by projecting the multichannel data onto the corresponding spatial filter.

Neural power spectra contain a broadband background that reflects non-oscillatory activity and can bias estimates of oscillatory amplitude or peak frequency if not accounted for; separating periodic and aperiodic spectral components therefore provides a more accurate characterization of oscillatory activity^36,38,39^. The PAF of the resulting component (hereafter GED-based PAF) was estimated from its power spectrum after correcting for the aperiodic (1/f) component using the FOOOF algorithm^39^ as implemented in FieldTrip^40^, with default settings (aperiodic mode: fixed; peak width limits: 0.5-12 Hz; no limit on the number of peaks; minimum peak height: 0; peak threshold: 2 SD). Power spectra were computed between 2 and 40 Hz using a multitaper FFT (1 Hz spectral smoothing, zero-padded to 5 s), and the estimated aperiodic component was subtracted from the original spectrum. GED-based PAF was defined as the frequency of maximum power in this aperiodic-corrected spectrum within the 7-13 Hz range.

The GED results were used in two ways in the analyses that follow. First, each participant’s GED-based PAF was used to construct the personalized alpha band-pass filters described above. Second, the GED spatial filter was used to obtain the participant-specific component time series for the FFT-based peak frequency analyses (see below).

#### Instantaneous frequency analysis

Instantaneous frequency (IF) was computed following the procedure introduced by Cohen^31^ and as implemented by Wutz et al.^21^. To isolate alpha-band activity, we conducted the IF analysis in two ways. First, to replicate the original study as closely as possible, induced sensor-level data were band-pass filtered using a fixed 8-12 Hz filter for all participants. Second, the same data were filtered using a personalized band-pass filter centered on each participant’s GED-based PAF (± 2 Hz). All subsequent IF computation steps were identical across the fixed and personalized filter analyses. For each trial, the analytic signal of the time series was obtained using a Hilbert transform. Instantaneous phase angles were extracted and unwrapped to remove discontinuities. IF was then computed as the first temporal derivative of the unwrapped phase time series and converted to Hz by scaling with the sampling rate and dividing by 2π^31^. To reduce the impact of phase slips, the IF time series was smoothed using median filtering. Median filters were applied ten times using window lengths spanning from 10 to 400 ms and the final IF estimate at each time point was defined as the median across these filtered time series.

Following Wutz et al.^21^, the primary analysis was conducted on all trials (correct and incorrect combined); both filter analyses were additionally repeated separately for correct and incorrect trials. Because trial counts differed across task conditions after cleaning, trial numbers were equated through random subsampling. For each participant and trial subset, the number of trials in the condition with fewer trials defined the sample size, and an equal number of trials was randomly selected without replacement from the other condition. This subsampling procedure was repeated 500 times, and IF estimates were averaged across subsamples to obtain stable condition-specific IF time courses.

Group-level effects were assessed using nonparametric cluster-based permutation testing (FieldTrip^40^) across participants, comparing IF between conditions in the time window from -0.5 to 0.5 s relative to stimulus onset^21^. A dependent-samples *t*-statistic was used with cluster-level multiple-comparison correction based on Monte Carlo permutation (1000 randomizations, in which condition labels were randomly permuted within participants). Clusters were formed across neighboring electrodes and time points using a cluster-forming threshold of *p* < .05, with a minimum of two neighboring electrodes per cluster. The sum of *t*-values within each cluster was used as the cluster-level statistic. Statistical testing was one-sided, reflecting the directional hypothesis that instantaneous alpha frequency would be higher during temporal segregation than temporal integration.

Because frequentist hypothesis tests cannot distinguish between a genuine absence of an effect and insufficient statistical power, group-level condition differences in instantaneous alpha frequency were additionally evaluated using one-sided Bayesian paired-samples t-tests with a default Cauchy prior (scale = 0.707), implemented in JASP^41^. For each participant and condition, IF was averaged across the channels and time points of the strongest cluster identified in the permutation test. Bayes factors between 1 and 3 were interpreted as weak, between 3 and 10 as moderate, and above 10 as strong evidence for the null hypothesis^42^.

### Fast Fourier Transform

Although IF analysis offers high temporal resolution, it is susceptible to noise in the phase estimate, particularly when signal-to-noise ratios (SNR) are low^17,31^. The differentiation step required to compute IF amplifies noise in the phase time series, and estimates can be further confounded by fluctuations in 1/f noise or alpha power^17,36^. FFT-based peak frequency estimation is less sensitive to these sources of noise and provides an independent, complementary measure of alpha frequency. Including an FFT analysis alongside the IF analysis therefore increases confidence in any observed effects and allows their robustness to be assessed across methodologically distinct approaches.

The FFT analysis was performed on participant-specific component time series, obtained by projecting each participant’s induced sensor-level data onto their own GED spatial filter. The resulting component signals were linearly detrended on a trial-by-trial basis to remove slow drifts. To allow comparison with the IF analysis, the same time window was used (-0.5 to 0.5 s relative to stimulus onset). Power spectra were computed separately for each trial after multiplication with a Hanning taper. Zero-padding was applied to obtain a frequency grid of 0.1 Hz. Because this analysis was not part of the direct replication, and because a functionally relevant modulation of alpha frequency should be expressed in successful (i.e., correct) trials, the primary FFT analysis was performed on correct trials only. For comparison, the analysis was repeated on all trials. As the number of trials differed across task conditions, trial counts were equated using random subsampling, following the same procedure as in the instantaneous frequency analysis. Power spectra were averaged across trials to obtain stable condition-specific spectral estimates.

To dissociate oscillatory activity from broadband spectral structure, power spectra were again corrected for the aperiodic (1/f) component using the FOOOF algorithm, as described above. For each condition, this involved fitting and removing a broadband aperiodic component prior to identifying oscillatory peaks^39^, thereby preventing the aperiodic background from biasing estimates of oscillatory peak frequency and amplitude. FFT-based PAF was defined as the frequency of maximum power in the aperiodic-corrected residual spectrum within the 7-13 Hz range, yielding a single alpha peak estimate per condition.

Group-level condition differences in FFT-based PAF were assessed using one-sided paired-samples *t*-tests, reflecting the directional hypothesis that PAF would be higher during the OET than during the MET. As in the IF analysis, these differences were additionally evaluated using one-sided Bayesian paired-samples *t*-tests with a default Cauchy prior (scale = 0.707), implemented in JASP^41^.

### Individual differences analysis

Individual differences were assessed using the task-specific thresholds derived from the calibration phase, defined as the ISI at which the fitted function crossed 50% correct (see *Behavioral data analysis*). According to the temporal integration window account, higher alpha frequency corresponds to a shorter temporal integration window. We therefore predicted lower thresholds for both tasks: a lower OET threshold, reflecting that segregation succeeds at shorter intervals (i.e., better performance), and a lower MET threshold, reflecting that integration already breaks down at shorter intervals (i.e., worse performance). In line with this, Wutz et al.^21^ reported that higher IF was marginally associated with lower OET thresholds (r = -.47, p < .066); however, they observed no such relationship for the MET thresholds.

To examine these relationships in the present data, we computed Spearman rank correlations between GED-based PAF and OET and MET thresholds, separately for each task. Unlike Wutz et al.^21^ who used IF, we used the GED-based PAF as the neural measure, as it provides a single, task-independent estimate per participant that is less sensitive to noise than IF. Both correlations were tested one-sided (H1: ρ < 0), and Holm-Bonferroni correction^43^ was applied across these two tests. For all correlations, 95% confidence intervals were computed using the Fisher z-transformation with the standard error for Spearman correlations^44^. To assess the robustness of these results, the analyses were repeated using the FFT-based PAF of correct trials, which was derived from the same GED component but estimated separately per condition and then averaged across the OET and MET.

In addition, based on the observed pattern of results, we conducted two post-hoc analyses to test an alternative account. If alpha frequency reflects a more general visual processing ability rather than the duration of temporal integration windows, a higher PAF should be associated with better performance in both tasks, that is, with a lower OET threshold but a higher MET threshold. First, because the one-sided test of the MET correlation does not address this opposite direction, the direction of this correlation was evaluated on the basis of its 95% confidence interval. Second, to capture this pattern in a single measure, we computed a signed threshold difference score for each participant (MET threshold - OET threshold). Because a higher MET threshold and a lower OET threshold both reflect better performance, higher values on this score indicate better overall performance. The signed threshold difference score was correlated with GED-based PAF using a two-sided Spearman rank correlation. This analysis was repeated with the FFT-based PAF as well.

## RESULTS

### Behavioral results

#### Calibration phase

After the calibration phase, a four-parameter logistic function was fitted to accuracy as a function of ISI, separately for each participant and task (for individual fits see Supplementary Fig. 1). Overall, the functions provided a good fit to the behavioral data (*R²* = .81 ± .15 SD for the MET and *R²* = .91 ± .07 SD for the OET). The intersection point of the fitted functions, which determined the participant-specific ISI used in the main experiment (Fig. 2a), averaged 32.29 ms ± 11.89 SD (Fig. 2b). This value reflects the temporal separation between the two displays at which performance in the two tasks was matched for each participant.

**Figure 2.**
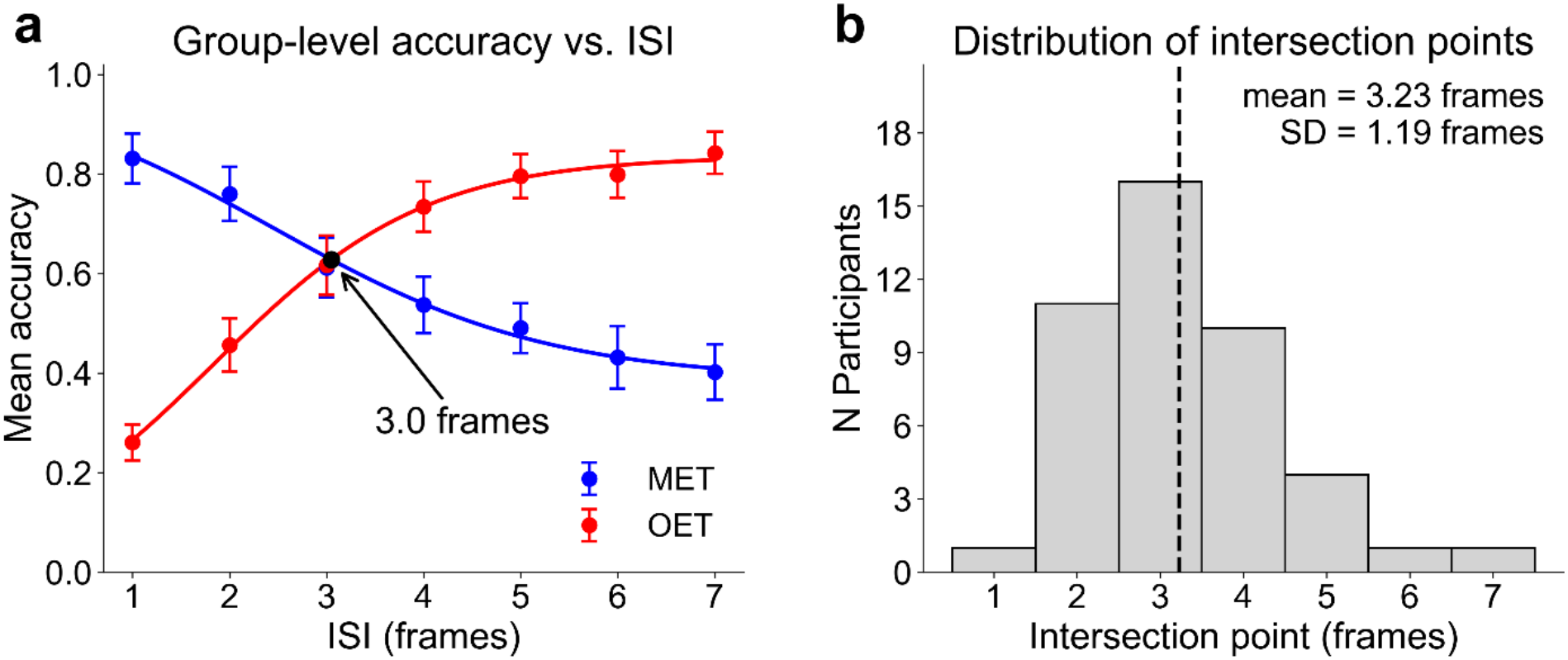
Group-level accuracy and distribution of participant-specific ISIs during the calibration phase. **a** Group-mean accuracy as a function of ISI, with logistic fits for the MET and OET. Error bars represent 95% confidence intervals across participants (N = 44). The black dot indicates the intersection of the two fitted functions based on group-mean accuracy. **b** Distribution of participant-specific intersection points of the fitted MET and OET functions, with the mean indicated by the dashed line (1 frame = 10 ms).

#### Main experiment phase

Behavioral performance in the main experimental phase indicated that task difficulty was successfully matched between the two tasks (Fig. 3a). Mean accuracy was 59.2% ± 11% SD for the MET and 58.4% ± 11% SD for the OET, with no significant difference between tasks (*t*(43) = 0.30, *p* = .776).

**Figure 3.**
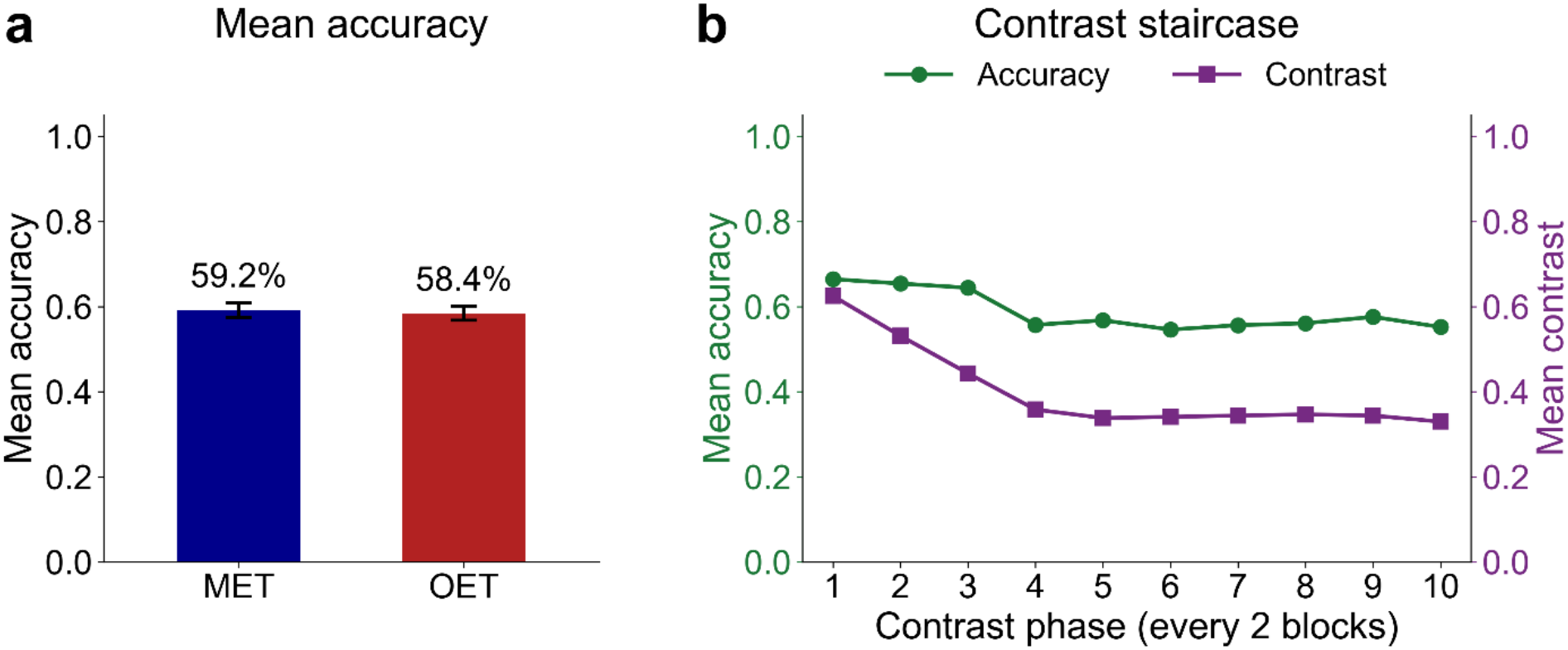
Behavioral performance and adaptive contrast adjustment during the main experimental phase. **a** Mean accuracy across participants for the MET and OET. Error bars represent ± 1 SEM across participants (N = 44). **b** Mean accuracy and mean stimulus contrast across contrast phases (two blocks per phase: one MET and one OET block), averaged across participants.

Stimulus contrast was adaptively adjusted using a staircase procedure (see *Methods*). As intended, the procedure kept performance within the target range of 40– 60% accuracy across the experiment, indicating successful stabilization of task difficulty over time (Fig. 3b).

### EEG results

#### No task-related modulation of IF

Because this analysis was a direct replication of Wutz et al.^21^, the primary analysis was conducted on all trials (correct and incorrect combined), using their original fixed 8-12 Hz band-pass filter. IF did not differ reliably between task conditions. Cluster-based permutation testing (across electrodes and time points) revealed no significant clusters (smallest cluster-level *p* = .550; Fig. 4a). A one-sided Bayesian paired-samples *t*-test performed on the strongest cluster identified in this analysis yielded weak evidence for the null hypothesis (BF₀₊ = 2.99).

**Figure 4.**
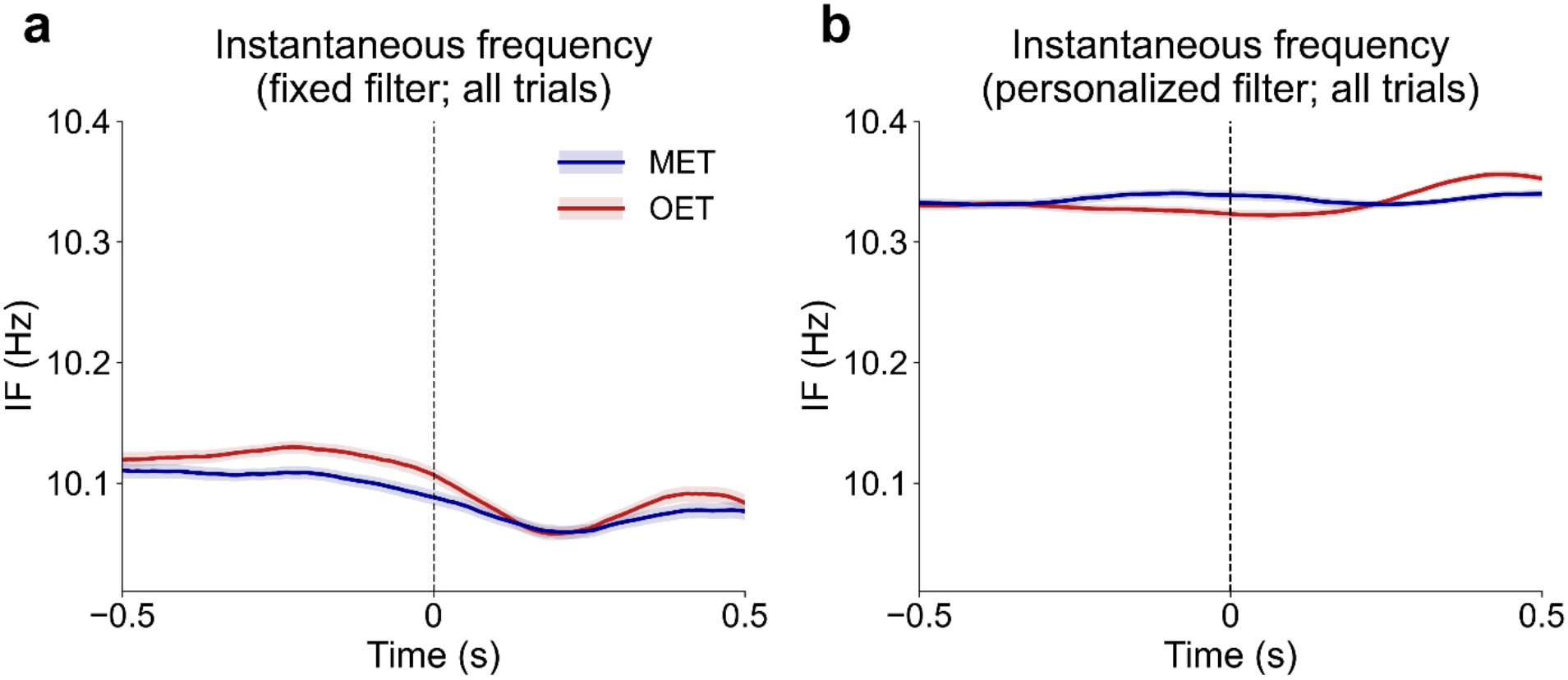
Instantaneous alpha frequency as a function of task condition and filter type on all trials. **a** IF time course using a fixed 8-12 Hz band-pass filter. **b** IF time course using a personalized band-pass filter (GED-based PAF ± 2 Hz). In both panels, IF was averaged over channels forming the strongest cluster from the corresponding cluster-based permutation test. Shaded areas represent ± 1 SEM across participants. The vertical dashed line indicates stimulus onset (0 s). No significant task-related clusters were identified in either analysis.

The first GED component showed a posterior topography (Fig. 5a), and GED-based PAF averaged 10.39 Hz ± 1.13 SD (range 7.00-12.80 Hz; Fig. 5b). The same analysis was repeated using the personalized band-pass filter (GED-based PAF ± 2 Hz; see *Methods*). This analysis likewise showed no significant clusters (smallest cluster-level *p* = .136; Fig. 4b), with a corresponding Bayesian test providing moderate evidence for the null hypothesis (BF₀₊ = 8.10).

**Figure 5.**
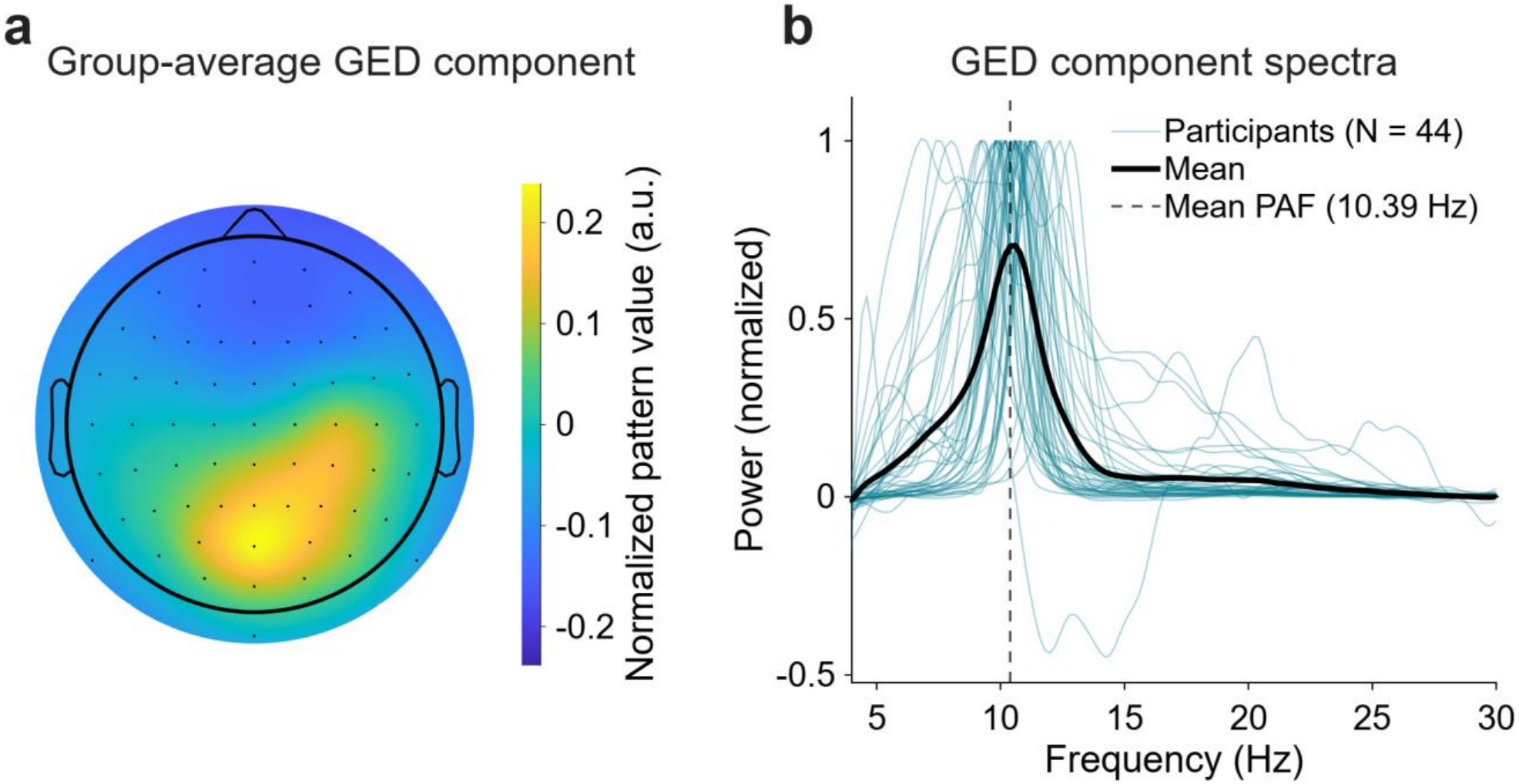
Topography and power spectra of the first GED component. **a** Group-average spatial pattern of the first GED component, from which alpha frequency measures were extracted. The pattern shows how strongly each electrode contributes to the component. For each participant, the pattern was normalized to its maximum absolute value before averaging (N = 44). Values near zero indicate little contribution. **b** Aperiodic-corrected power spectra of the first GED component for each participant (thin lines) and group mean (thick line). Each participant’s spectrum was normalized to its maximum between 7 and 13 Hz before averaging. The dashed line indicates the mean GED-based PAF.

Following Wutz et al.^21^, who reported the effect for both correct and incorrect trials separately, we additionally examined these trial types separately with both filters. None of these analyses revealed significant differences between conditions (Supplementary Fig. 2). For correct trials, cluster-based permutation testing revealed no significant clusters (smallest cluster-level *p* = .296 for personalized filter; *p* = .841 for fixed filter), and Bayesian tests provided weak to moderate evidence for the null hypothesis (BF₀₊ = 6.37 and 1.86). Likewise, for incorrect trials, no significant clusters emerged (smallest cluster-level *p* = .759 for personalized filter; *p* = .184 for fixed filter) with Bayesian tests providing weak to moderate evidence for the null result in both cases (BF₀₊ = 4.55 and 1.91).

#### No task-related modulation of PAF in FFT analyses

In line with the IF results, FFT-based PAF did not differ between task conditions. For correct trials, mean FFT-based PAF was 10.52 Hz in the OET and 10.51 Hz in the MET (*t*(43) = 0.14, *p* = .445; Fig. 6), and the Bayesian test provided moderate evidence for the null hypothesis (BF₀₊ = 5.48). Repeating the analysis on all trials yielded the same pattern (OET: 10.54 Hz, MET: 10.54 Hz; *t*(43) = -0.20, *p* = .579, BF₀₊ = 7.10; Supplementary Fig. 3).

**Figure 6.**
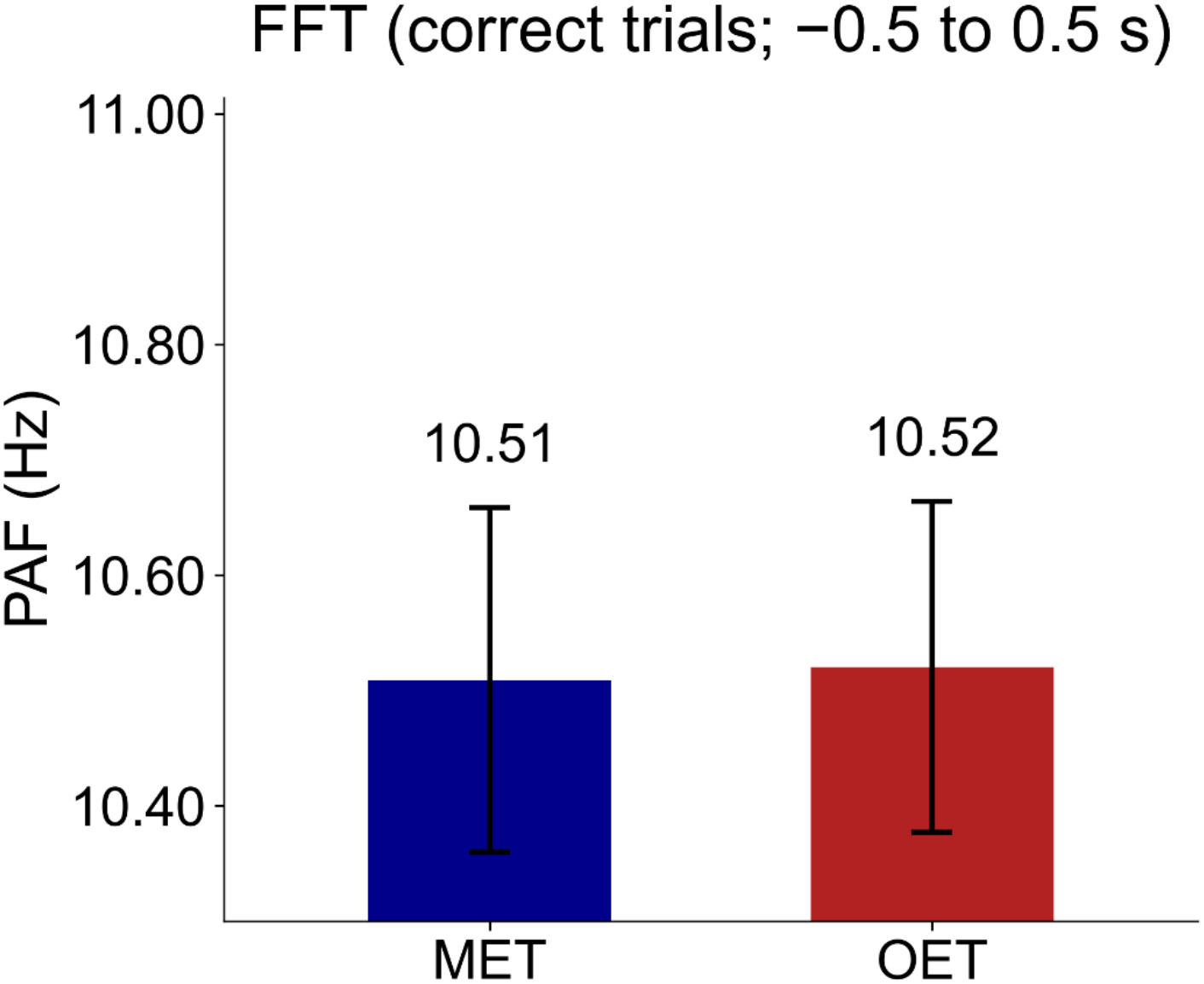
FFT-based PAF for the MET and OET on correct trials. FFT-based PAF for the MET and OET, based on correct trials in the -0.5 to 0.5 s window relative to stimulus onset. FFT-based PAFs were determined per participant from the FFT power spectrum. Error bars represent ± 1 SEM across participants (N = 44).

Alpha power has also been linked to temporal perception, predicting simultaneity judgments of multisensory events^45,46^. In an audiovisual temporal order task, trial-by-trial fluctuations in alpha power, but not in IF, predicted temporal sensitivity^47^. Task demands might therefore be implemented through changes in alpha power rather than frequency.

We examined this in a post-hoc analysis comparing instantaneous alpha power between the OET and MET. Alpha power did not differ between tasks either (see Supplementary Note 1 and Supplementary Fig. 4).

#### Higher PAF is associated with better overall task performance

Higher GED-based PAF was associated with lower OET thresholds (ρ = -.34, 95% CI [-.59, -.04], *p* = .011, Holm-corrected *p* = .022; Fig. 7a), indicating that participants with higher alpha frequencies could segregate the two displays at shorter intervals during the OET. Contrary to the temporal integration window account, the correlation between GED-based PAF and MET thresholds was positive rather than negative, although its confidence interval included zero (ρ = .26, 95% CI [-.04, .52], *p* = .958, Holm-corrected *p* = .958; Fig. 7b). Together, these correlations suggested that a higher PAF may be associated with better performance in both tasks, rather than with a trade-off between them. To test this, we conducted a post-hoc analysis using the signed threshold difference score (MET threshold - OET threshold) as an index of overall task performance. This analysis revealed a positive correlation between GED-based PAF and overall performance (ρ = .44, 95% CI [.15, .66], *p* = .003, two-sided; Fig. 7c).

**Figure 7.**
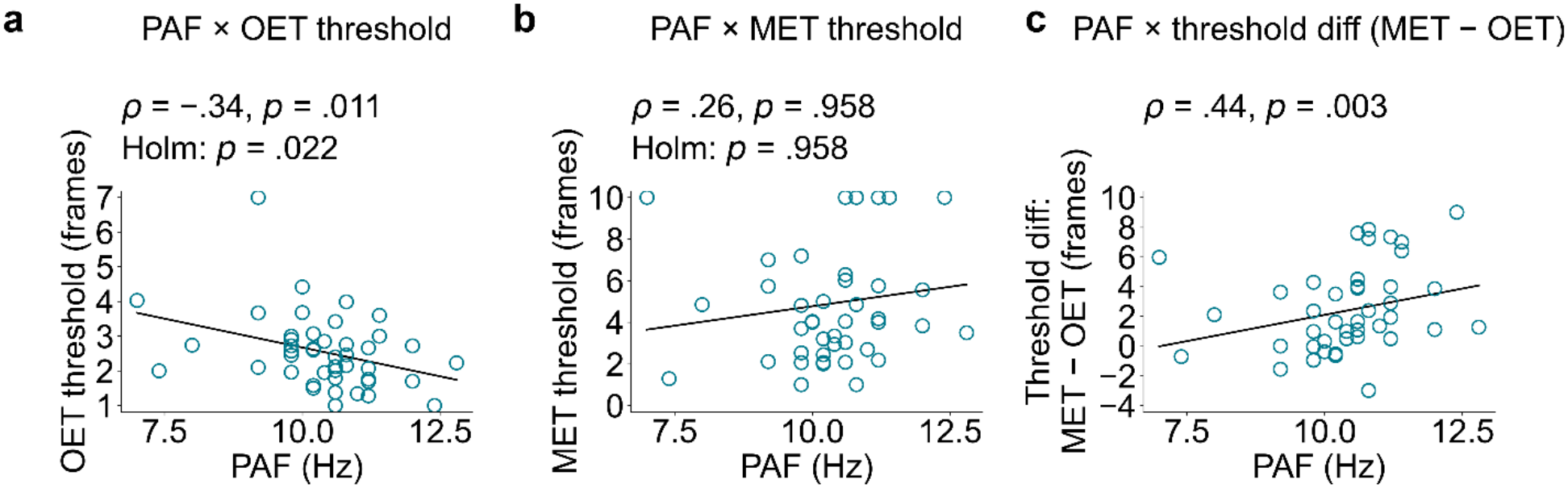
Correlations between GED-based PAF and 50% thresholds. **a** GED-based PAF against the OET threshold. Lower thresholds indicate that participants can segregate the two displays at shorter intervals (i.e., better segregation performance). **b** GED-based PAF against the MET threshold. Higher thresholds indicate that participants can integrate the two displays over longer intervals (i.e., better integration performance). **c** GED-based PAF against the signed threshold difference (MET - OET threshold), a post-hoc measure of overall task performance: higher values reflect better overall performance. Each dot reflects one participant (N = 44). Thresholds are expressed in frames (1 frame = 10 ms).

The same pattern was observed when the FFT-based PAF of correct trials, averaged across the OET and MET, was used instead of the GED-based PAF (M = 10.51 Hz ± 0.93 SD; OET thresholds: ρ = -.32, 95% CI [-.57, -.02], *p* = .018, Holm-corrected *p* = .035; MET thresholds: ρ = .33, 95% CI [.03, .58], *p* = .987, Holm-corrected *p* = .987; signed threshold difference score: ρ = .53, 95% CI [.26, .72], *p* < .001). GED-based and FFT-based PAF estimates were strongly correlated (ρ = .87, *p* < .001).

## DISCUSSION

The present study aimed to replicate the finding that alpha frequency is strategically adjusted to the temporal demands of a task, with faster alpha in preparation for temporal segregation and slower alpha in preparation for temporal integration^21^. Our data did not confirm this finding. Compared to the original study, we increased both the sample size (N = 44) and the number of trials per condition (450). We additionally estimated alpha frequency using a personalized filter and an FFT-based analysis. Peri-stimulus alpha frequency did not differ systematically between the OET and MET, and Bayesian analyses consistently favored the null hypothesis. Individual differences in PAF, however, did predict performance. Participants with a higher PAF were able to segregate the two displays at shorter intervals, but did not perform worse on the integration task. A post-hoc analysis indicated better overall performance across both tasks. Our study, therefore, provides evidence against the idea that alpha oscillations set the trade-off between segregation and integration by determining the length of temporal integration windows. Instead, the data suggest that PAF reflects the general precision of visual processing.

In contrast to others^21,23^, and using the analysis choices most favorable for finding a true effect, we found moderate evidence that alpha frequency was *not* modulated according to temporal task demands. With a fixed-filter IF, the analysis closest to the original, we found weak evidence that alpha frequency was not modulated by task condition. Moreover, the Bayes factors for IF likely underestimate the evidence for the null: because they were computed on the cluster showing the strongest effect in the predicted direction, they are biased towards the alternative hypothesis. The effects found by Wutz et al.^21^ and Sharp et al.^23^ might have been inflated due to their small samples and/or trial counts^30^. Below, we consider other methodological differences that may account for this discrepancy.

First, our analysis choices are unlikely to have caused the discrepancy between our results. We estimated alpha frequency using IF, with both the fixed filter of Wutz et al.^21^ and a filter centered on each participant’s PAF, on all, correct and incorrect trials. In addition, we used an FFT-based estimate on a GED component that was constructed independently of task condition, on correct and all trials. All of these analyses converged on the same result: alpha frequency did not differ between tasks.

Second, a true effect, which Wutz et al.^21^ and Sharp et al.^23^ were able to find using MEG, may not have been detectable with EEG. MEG is less affected than EEG by the spatial smearing caused by the varying conductivity of head tissues^48^. Wutz et al.^21^ suggested that mixing with non-modulating sources dilutes the effect at the sensor level, as the task-related difference in source-localized alpha frequency was roughly ten times larger than on the scalp, and such dilution may be even stronger in EEG. We therefore cannot exclude that a small effect was diluted beyond detection in the present data.

Beyond these methodological differences, the broader evidence for strategic modulation of alpha frequency is limited. Although theta frequency has been shown to adapt to task demands^25–27^, task-related modulation of alpha frequency according to temporal task demands has been reported outside the MET/OET paradigm in only one other paradigm: the bistable Ternus display (Han et al.^24^, see *Introduction*). However, this task differs fundamentally from the present one: rather than requiring participants to integrate or segregate stimuli to respond correctly, it required them to report which of two interpretations of the ambiguous Ternus display they perceived, at an individually calibrated threshold interval at which both percepts can occur. Thus, these findings show that alpha frequency can shift with instructions that bias the interpretation of an ambiguous stimulus, but not whether alpha frequency is adjusted when temporal integration or segregation is required to respond correctly, as in the MET/OET paradigm.

Alpha frequency has also been shown to vary with other task demands^49^. Samuel et al.^50^ recorded EEG during a Sternberg working memory task. They found that alpha frequency was systematically modulated by memory load, but the direction of this modulation differed between task stages: frequency decreased with increasing load during encoding but increased with increasing load during retention and retrieval. Together, these studies suggest that whether, and in which direction, alpha frequency is modulated depends on the type of task. Still, how this finding fits with the temporal integration window account, remains unclear.

More fundamentally, this theory presupposes that changes in alpha frequency alter temporal resolution, yet evidence for such a relationship is mixed. Stimulation intended to speed up or slow down alpha oscillations has been found to alter temporal integration and segregation, using tACS^11,19^ or rhythmic sensory stimulation^20,51^. Using the present paradigm, Ronconi et al.^52^ found that parietal tACS at PAF ± 2 Hz neither produced a frequency-specific shift in alpha frequency after stimulation nor affected integration or segregation performance. Moreover, other studies found that alpha frequency did not predict temporal sensitivity, either from trial to trial or between individuals^16,47^. These findings suggest that the relationship between alpha frequency and temporal resolution is more complex than originally proposed (see also Keitel et al.^29^). Task demands might instead be implemented through changes in alpha power, which has been linked to temporal sensitivity^47^, but alpha power did not differ between tasks in the present study either (see Supplementary Note 1). Taken together, task-related modulation of alpha frequency has been reported in a few studies, but the present findings, obtained under conditions most favorable for detecting it, question its robustness.

At the between-participant level, the temporal integration window account posits that faster alpha oscillations produce shorter integration windows^11,14^. Participants with a higher PAF should therefore segregate stimuli at shorter intervals, but also fail to integrate them at shorter intervals, resulting in a trade-off between segregation and integration. Our OET results were consistent with this prediction, confirming the trend reported by Wutz et al.^21^ and in line with a meta-analysis linking higher PAF to finer temporal resolution^15^. However, better segregation would also be expected if a higher PAF reflects more precise visual processing. Only integration performance can distinguish between these two accounts. The MET results did not support the predicted trade-off: participants with a higher PAF did not perform worse. Instead, our post-hoc signed threshold difference score indicated that participants with a higher PAF actually performed better overall.

A main advantage of the MET/OET paradigm is that it allows a symmetric evaluation of integration and segregation. In contrast, most previous studies linking alpha frequency to temporal integration windows used tasks in which integration and segregation are two outcomes of a single perceptual judgment. In the two-flash fusion task^14,16,53^, for instance, participants report whether they perceived one or two flashes; reporting a single flash when two were presented is an error, and the threshold reflects how close in time two flashes can be while still being perceived as separate. Similarly, Marsicano et al.^54^ presented alternating gratings that were perceived either as a single fused plaid (integration) or as two alternating gratings (segregation), depending on the alternation speed, and found that higher PAF was associated with narrower integration windows. In these tasks, however, one of the two percepts does not correspond to the physical stimulus. A more precise observer will therefore report the physical stimulus more often, which in these tasks is indistinguishable from a shorter integration window. In the MET/OET paradigm, by contrast, integration is not identified as a failure to segregate (which could be due to any number of reasons; see Samaha and Romei^15^), but as a success on a task specifically requiring integration. This allowed us to distinguish between window length and general precision.

Together, our findings are consistent with several lines of research suggesting a more general role of alpha frequency in visual processing. Within individuals, PAF increases with cognitive demands^49^, which may explain why it did not differ between the MET and OET: the two tasks differ in their temporal requirements, but were matched in difficulty. Behaviorally, higher PAF has also been linked to perceptual precision in tasks that do not require temporal integration or segregation. For example, participants with a higher PAF need less contrast to detect a target^55^ and discriminate visual targets more accurately, both with and without a subsequent mask^56^. Moreover, trial-by-trial fluctuations in alpha frequency predict detection sensitivity and accuracy^57^. Our individual-differences findings should nevertheless be replicated. Although our sample exceeds that of earlier studies using this paradigm, it is modest for individual-differences analyses, and the thresholds were estimated from a limited number of calibration trials (98 per task), which may have added measurement noise. Larger samples and longer calibration phases would provide more reliable estimates.

## CONCLUSION

The present study provides evidence that alpha frequency is not strategically modulated to the temporal demands of a task: Bayesian analyses favored the absence of task-related modulation, rather than merely failing to detect it. Individual differences in alpha frequency were, however, related to performance: a higher PAF was associated with better performance on both tasks. Alpha frequency may thus reflect the general precision of visual processing, but its mechanistic role remains to be resolved.

## Author contributions

K.D. conducted this study as part of a master’s research internship at Ghent University, supervised by R.E.L. and T.V. R.E.L., K.D., and T.V. designed the replication study; R.E.L. and K.D. programmed the experiment; K.D. collected the data with assistance from R.E.L.; K.D., R.E.L. and T.V. analyzed the data; K.D., R.E.L. and T.V. wrote the manuscript; R.E.L. and T.V. provided feedback on previous drafts of the manuscript. All authors approved the final version.

## Code availability statement

The MATLAB and Python code used to generate the results is available on Zenodo^58^ (https://doi.org/10.5281/zenodo.25103386).

## Data availability statement

The anonymized data that support the findings of this study are available on Zenodo^59^ (https://doi.org/10.5281/zenodo.25105236).

