## Supplementary information for "Does alpha frequency support temporal parsing in visual perception?"

kirsten.devolder@kuleuven.be

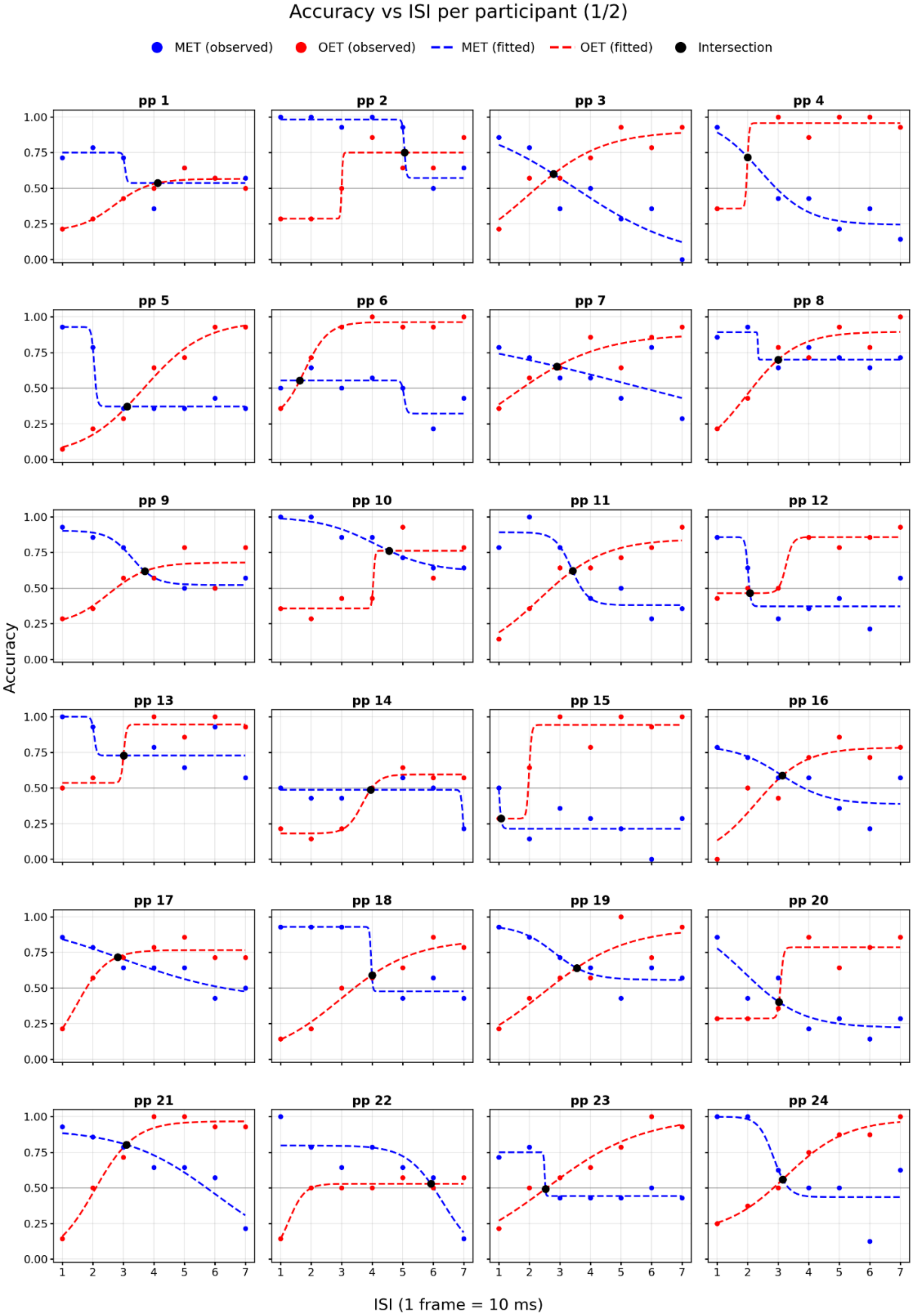

Accuracy vs ISI per participant (1/2)
MET (observed)
OET (observed)
MET (fitted)
OET (fitted)
Intersection
pp 1
pp 2
pp 3
pp 4
pp 5
pp 6
pp 7
pp 8
pp 9
pp 10
pp 11
pp 12
pp 13
pp 14
pp 15
pp 16
pp 17
pp 18
pp 19
pp 20
pp 21
pp 22
pp 23
pp 24
1.00
0.75
0.50
0.25
0.00
1 2 3 4 5 6 7
Accuracy
ISI (1 frame = 10 ms)


1

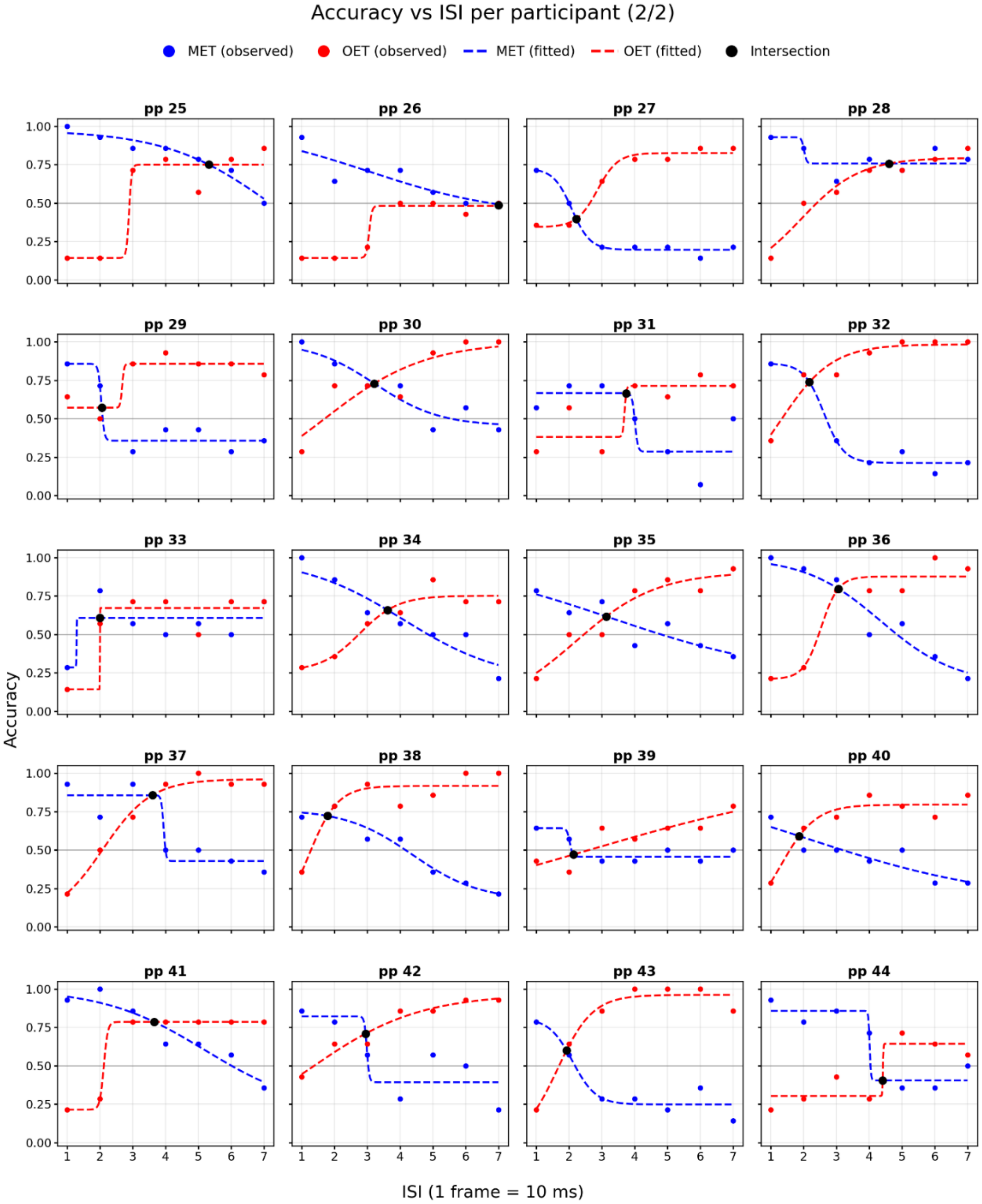

Accuracy vs ISI per participant (2/2)
MET (observed)
OET (observed)
MET (fitted)
OET (fitted)
Intersection
pp 25
pp 26
pp 27
pp 28
pp 29
pp 30
pp 31
pp 32
pp 33
pp 34
pp 35
pp 36
pp 37
pp 38
pp 39
pp 40
pp 41
pp 42
pp 43
pp 44
Accuracy
1.00
0.75
0.50
0.25
0.00
1 2 3 4 5 6 7
ISI (1 frame = 10 ms)


2

**Supplementary Figure 1 | Individual accuracy as a function of ISI during the calibration phase.** Accuracy as a function of ISI for each participant (N = 44), with logistic fits for the MET and OET. Each data point is based on 14 trials. The black dot indicates the intersection of the two fitted functions, which determined the participant-specific ISI used in the main experiment.

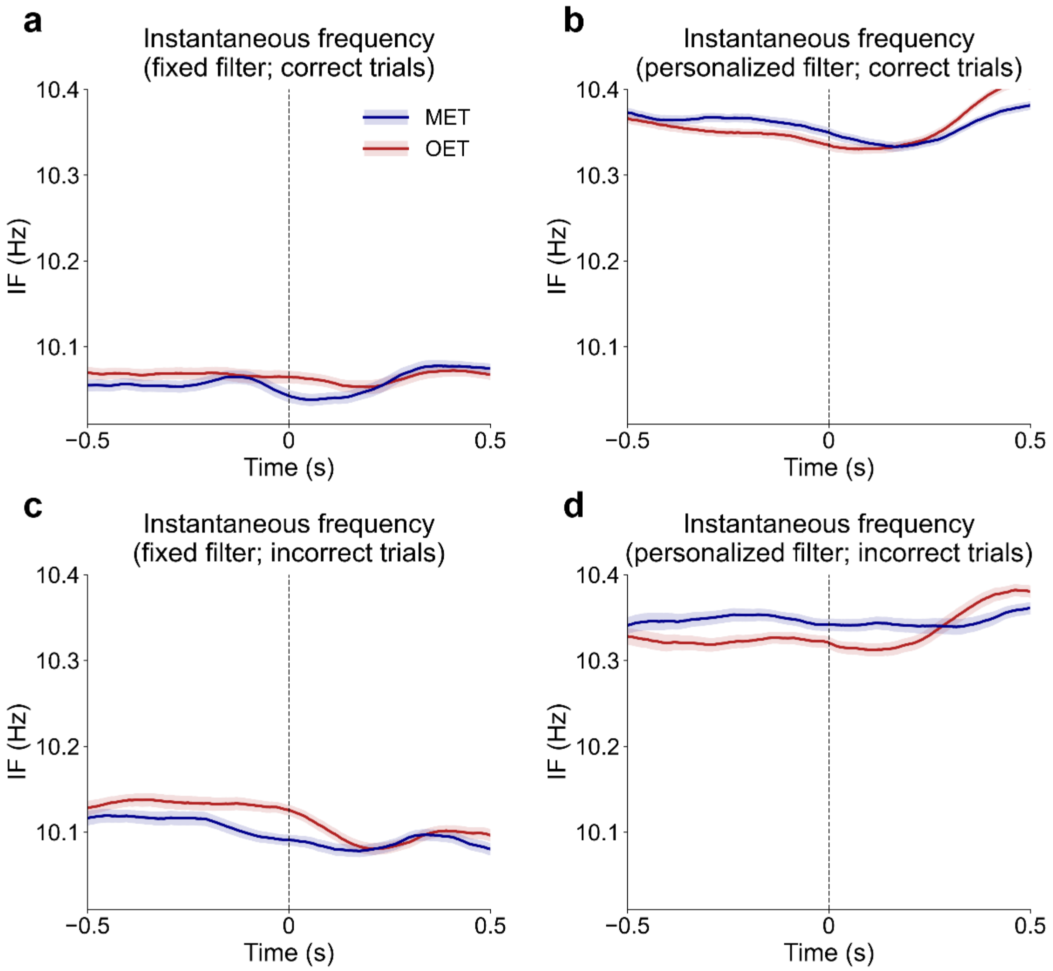


**Supplementary Figure 2 | Instantaneous alpha frequency as a function of task condition and filter type on correct and incorrect trials.** **a** IF time course on correct trials using a fixed 8-12 Hz band-pass filter. **b** IF time course on correct trials using a personalized band-pass filter (GED-based PAF ± 2 Hz). **c** IF time course on incorrect trials using the fixed filter. **d** IF time course on incorrect trials using the personalized filter. In each panel, IF was averaged over channels forming the strongest (non-significant) cluster from the corresponding cluster-based permutation test. Shaded areas represent ± 1 SEM across participants. The vertical dashed line indicates stimulus onset (0 s). No significant task-related clusters were identified in any of the analyses.

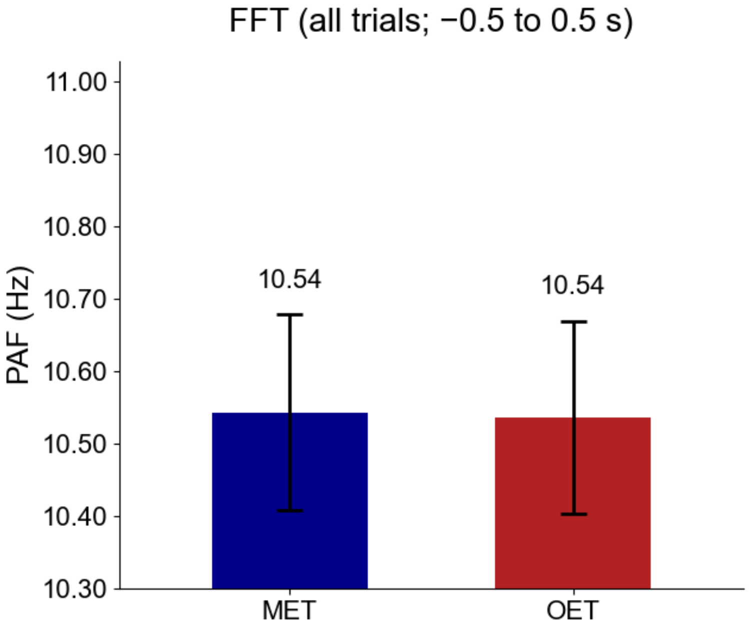


**Supplementary Figure 3 | FFT-based PAF for the MET and OET on all trials.** FFT-based PAF for the MET and OET, based on all trials (correct and incorrect combined) in the -0.5 to 0.5 s window relative to stimulus onset. PAFs were determined per participant from the FFT power spectrum. Error bars represent ±1 SEM across participants (N = 44). PAF did not differ between tasks ($t(43) = -0.20$, $p = .579$, $BF_{0+} = 7.10$).

### Supplementary Note 1: Instantaneous alpha power

The analysis reported in the main text revealed no task-related modulation of alpha frequency. To examine whether the task conditions instead differed in alpha power, we conducted a post-hoc analysis of instantaneous power (IP).

The analysis was identical to the IF analysis (see *Methods*), except that IP rather than IF was extracted from the analytic signal. Induced sensor-level data were band-pass filtered using the personalized filter (GED-based PAF ± 2 Hz). The analysis was conducted on all trials and repeated for correct trials only. As in the IF analysis, trial numbers were equated across task conditions through random subsampling (500 iterations), and group-level differences between the OET and MET were assessed using cluster-based permutation testing (-0.5 to 0.5 s relative to stimulus onset; 1000 randomizations; cluster-forming threshold $p < .05$), complemented by Bayesian paired-samples *t*-tests on the strongest cluster. Because there was no directional prediction for power, all tests were two-sided.

IP did not differ reliably between task conditions. For all trials, cluster-based permutation testing revealed no significant cluster (smallest cluster-level $p = .121$; Supplementary Fig. 4a), and the Bayesian test yielded weak evidence for the null hypothesis ($BF_{01} = 1.42$). For correct trials, likewise no significant clusters emerged (smallest cluster-level $p = .070$; Supplementary Fig. 4b), with the Bayesian test providing moderate evidence for the null hypothesis ($BF_{01} = 5.89$).

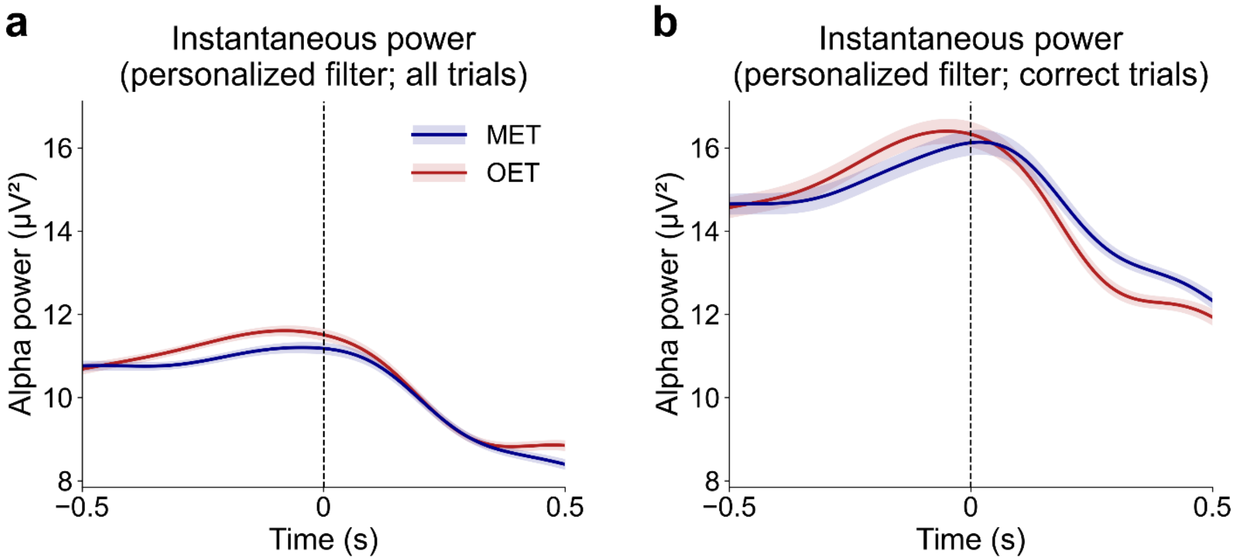


**Supplementary Figure 4 | Instantaneous alpha power as a function of task condition on all trials and correct trials. a** IP time course on all trials. **b** IP time course on correct trials. In both panels, data were filtered using the personalized band-pass filter (GED-based PAF ± 2 Hz) and power was averaged over channels forming the strongest (non-significant) cluster from the corresponding cluster-based permutation test. Shaded areas represent ±1 SEM across participants. The vertical dashed line indicates stimulus onset (0 s). No significant task-related clusters were identified in either analysis.
